# TRM-inclusive mechanistic modeling of delayed-onset psoriasis relapse after guselkumab withdrawal

**DOI:** 10.64898/2026.12.21.775827

**Authors:** L. Asztalos, N. Juhász, M. Nagy, F. A. Bartha, G. Röst, R. Gyulai

**Affiliations:** Department of Dermatology and Allergology, Albert Szent-Györgyi Medical School, University of Szeged, Szeged, Hungary; Bolyai Institute, University of Szeged, Szeged, Hungary; Hungarian Centre of Excellence for Molecular Medicine (HCEMM), Szeged, Hungary; Department of Dermatology, Venerology and Oncodermatology, Faculty of Medicine, University of Pécs, Pécs, Hungary

## Abstract

Psoriasis is a chronic inflammatory skin disease in which scaly patches (plaques) can recur at the same sites after months of remission. Tissue-resident memory T (TRM) cells can persist in resolved skin, but their potential to drive delayed relapse without new external triggers remains incompletely understood.

By developing a mechanistic model incorporating TRM cells, we show that clinically resolved skin can remain dynamically committed to relapse.

In our simulations, the IL-23 inhibitor guselkumab cleared psoriatic plaques, but TRM cell numbers remained elevated. Guselkumab withdrawal was followed by about three months of apparent remission and then rapid relapse without a new trigger. After longer treatment, the plaque no longer recurred spontaneously. A brief immune stimulus was sufficient to induce relapse, but only in the presence of elevated TRM cell numbers. Our mathematical model demonstrates that TRM-mediated inflammatory feedback is sufficient to generate both delayed spontaneous relapse and heightened susceptibility to triggers.

## 1 Introduction

Psoriasis is a chronic, immune-mediated inflammatory skin disorder affecting 1-3% of the world’s population, presenting with inflamed and scaly plaques [1]. Although its exact etiology remains unclear, the condition stems from a complex interplay of genetic and environmental triggers. While currently incurable, targeted management can effectively clear symptoms and improve patients’ quality of life.

Although a wide range of therapies exists for psoriasis, several conventional options carry the risk of adverse effects. Recent advances in targeted biologic therapies, however, have transformed management strategies by introducing novel cytokine inhibitors to clinical practice (specifically cytokine inhibitors targeting TNF*_α_*, IL-17, or IL-23) [2].

Upon therapy discontinuation, disease recurrence is common, with lesions recurring at the same anatomical sites. This phenomenon of local “disease memory” indicates that pathogenic cells persist in clinically resolved skin and can subsequently re-ignite local inflammation. In particular, tissue-resident memory T (TRM) cells have emerged as key drivers of relapse. Studies have shown that the number of TRM cells is significantly increased in psoriatic skin samples and, most importantly, in resolved skin as well [3, 4]. TRM cells have an important role in ensuring long-term local immune surveillance against microbes, and healthy skin contains a substantial population of TRM cells [5]. However, in inflammatory skin conditions such as atopic dermatitis and psoriasis, the retention of cytokine-producing T and TRM cell populations can be linked to rapid disease relapse [3, 6, 7].

The persistence of immune memory after clinical resolution raises the question of how underlying cellular and molecular processes shape the subsequent course of psoriasis. Mathematical modeling provides a framework for integrating these processes and examining the dynamical consequences of their interactions and regulatory feedback. By translating biological hypotheses into quantitative relationships, models allow us to investigate whether proposed mechanisms are sufficient to generate particular patterns of disease activity, including prolonged remission followed by relapse.

Tissue-resident memory T cells have been mathematically modeled across several pathologies to capture their interactions with the broader immune system. For instance, [8] combined an ordinary differential equation (ODE) model of post-transplant T cell reconstitution, tracking the origin and migration dynamics between skin TRMs and circulating cTRMs, with experimental analyses demonstrating the pro-inflammatory role of cTRMs in graft-versus-host disease. Similarly, mathematical models of herpes simplex virus (HSV-2) incorporated TRM cells to elucidate the drivers of rapid viral clearance [9, 10]. ODE models are widely used to study psoriasis, ranging from foundational models [11] to more complex formulations that can predict treatment outcomes and help individualise therapies such as UVB phototherapy [12]. However, existing models primarily focus on the onset of lesions, and even those incorporating therapeutic interventions do not elaborate the immunologic background of disease relapse.

Our work aims to develop an extended ordinary differential equation framework that explicitly incorporates TRM cells to capture post-treatment remission and relapse dynamics. In our model, the term TRM refers specifically to the subset of TRM cells assumed to be capable of contributing to psoriatic inflammation. We extend the bistable psoriasis model of Shmarov et al. [12] with quiescent (*Q*) and activated (*A*) TRM compartments, coupled to nonlinear inflammatory feedback and guselkumab-mediated IL-23 inhibition [13]. We choose to model an IL-23 inhibitor, because IL-23 is strongly linked to maintaining a resident type-17 T-cell pool and this motivates an IL-23-sensitive representation of TRM replenishment and activation [14]. Our extension allows apparent recovery of the epidermal and cytokine variables to coexist with a hidden TRM state capable of driving recurrence. We demonstrate that guselkumab can suppress epidermal and cytokine variables below their respective transition-equilibrium values, yet withdrawal can be followed by several weeks of near-quiescence and then rapid relapse without renewed external forcing. Rather than serving as a patient-specific prognostic tool, our central contribution is thus a constructive numerical demonstration of mechanistic sufficiency: persistent cellular memory can drive rapid recurrence after a quiet interval prolonged by residual guselkumab within a bistable ODE system.

## 2 Results

Building on evidence that persistent TRM cells contribute to local disease memory, we tested whether a mechanistic model could reproduce the dynamics of plaque relapse after guselkumab withdrawal. To address this question, we developed a mathematical model of plaque psoriasis that explicitly tracks quiescent and activated TRM cells. In the withdrawal simulation, keratinocyte density remained low for several weeks before rising towards its pretreatment level without an additional external trigger. When we repeated the simulation and reset both the quiescent and activated TRM populations to their levels in the resolved state, keratinocyte density remained low throughout follow-up. To our best knowledge, this is the first mechanistic ODE model to explicitly incorporate TRM cell persistence and reproduce the dynamics of psoriasis relapse following guselkumab withdrawal.

### 2.1 A TRM-inclusive model of plaque psoriasis

We extended the ODE model of Shmarov et al. [12], which couples epidermal turnover to local inflammation. At the start of treatment, the modelled site contains an established plaque with an elevated density of keratinocytes. Keratinocytes make up the majority of epidermal cells and are represented by three populations in the model: stem cells (*SC*), transit-amplifying keratinocytes (*TA*), and differentiated keratinocytes (*D*). We use their combined density, *K* = *SC* + *TA* + *D*, to track plaque resolution and recurrence at that site.

Immune cells are denoted as *DC* and *T*, representing dendritic cells and T cells. Following the baseline model, our approach incorporates inflammatory mediators as distinct compartments, comprising a combined IL-17/IL-22 signal, IL-23, TNF*_α_*, and keratinocyte-derived growth factors (*GF*), as seen in Figure 1. Parameter definitions follow [12], but we omit its downstream apoptotic-cell compartment, which has no feedback on these equations.

**Figure 1:**
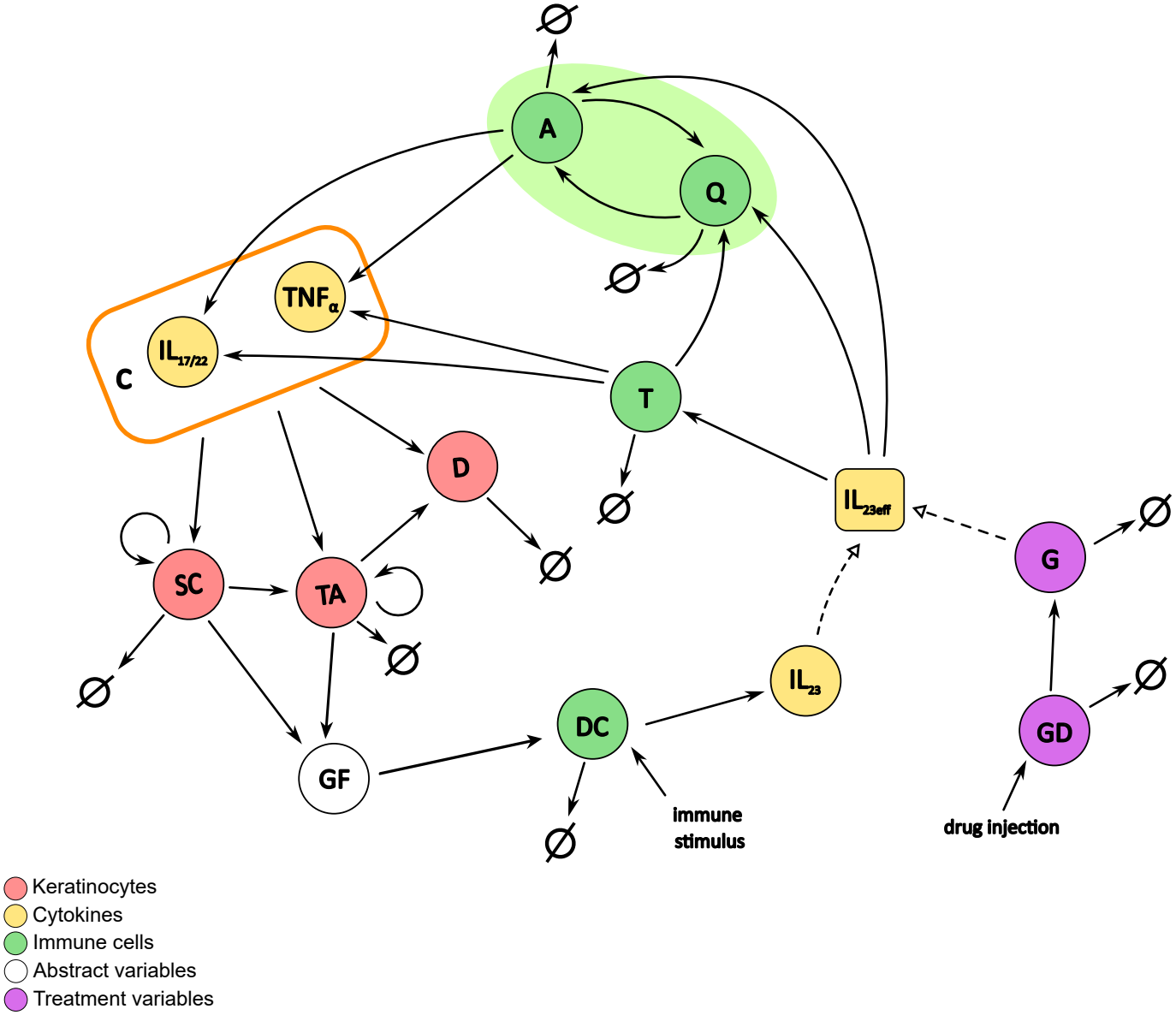
The model diagram of the extended system. The keratinocyte equations use the combined cytokine signal *C* = *IL*_17*/*22_ +*TNF_α_*. The activated and quiescent TRM cell populations are denoted by *A* and *Q*, respectively. *GD* is the absorption depot for guselkumab, *G* is the active drug compartment and *IL*_23eff_ captures the effective IL-23 signal remaining after guselkumab neutralisation. The remaining compartments are derived from the baseline model [12].

To incorporate TRM cells as key mediators of local immune memory [3], we added quiescent (*Q*) and activated (*A*) compartments for the psoriasis-prone TRM subset. Specifically, in our model, *Q* and *A* do not represent the total pool of skin-resident TRM cells, but rather two functional states of the specific TRM subpopulation implicated in psoriasis, while T now denotes the non-TRM inflammatory T-cell population. Activated TRM cells contribute to IL-17/IL-22 and TNF*_α_* production alongside the non-TRM inflammatory T cells, whereas quiescent cells have no direct cytokine output. The total TRM density is defined as TRM*_total_* = *Q* + *A*.

IL-23 provides a route by which the inflammatory feedback can influence the resident population. We represent this dependence through two modelling assumptions. The available IL-23 signal promotes recruitment from *T* into *Q*, replenishing the quiescent population [14], and increases the rate at which cells in *Q* become activated. Together, these processes couple local immune memory to the pathway targeted by guselkumab (Figure 1).

To follow this pathway through treatment and withdrawal, we represent scheduled guselkumab injections as pulses into a subcutaneous absorption depot (*GD*). Drug passes from the depot into an active circulating compartment (*G*), from which it is cleared. Circulating guselkumab neutralises IL-23 in a concentration-dependent manner [13]. In the model, effective IL-23 (*IL*_23,eff_) represents the signal that remains available to cells after guselkumab binds IL-23. The baseline production and decay terms of IL-23 remain unchanged under guselkumab treatment.

The interaction between quiescent and activated memory cells is highlighted in Figure 1, shown magnified in Figure 2, and can be represented in the form of the following equations:

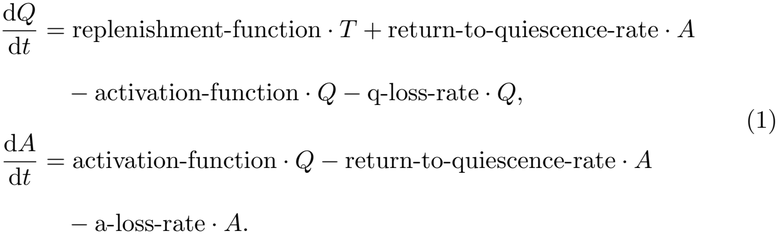

**Figure 2:**
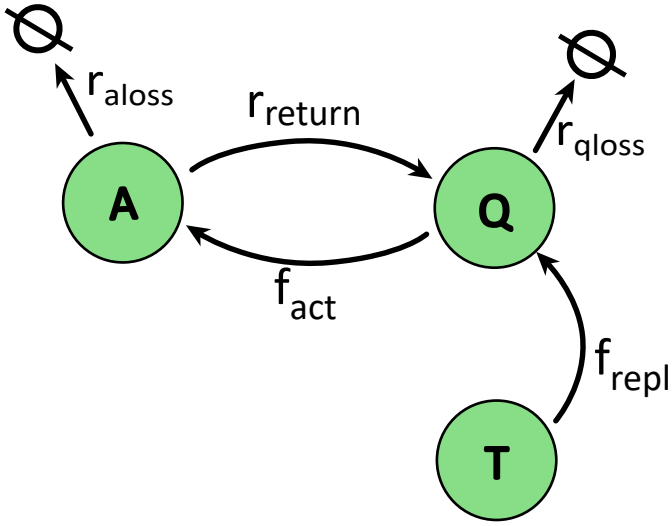
Detailed diagram of T-cell compartment interactions. *T* denotes non-TRM cells, while *Q* and *A* represent the quiescent and activated TRM compartments, respectively. Rates (*r*) and functions (*f*) correspond to those in equation (1).

The resulting complete ODE system is presented in the Supplementary material.

To determine which steady states the modeled site can sustain, we examined the drug-free equilibria of the extended system. At these equilibria, *GD* = *G* = 0 and all cell densities and mediator concentrations are constant. For the reference parameter set, the steady-state equations have exactly three solutions with positive cell and mediator densities (Figure 3, Section 4.4).

**Figure 3:**
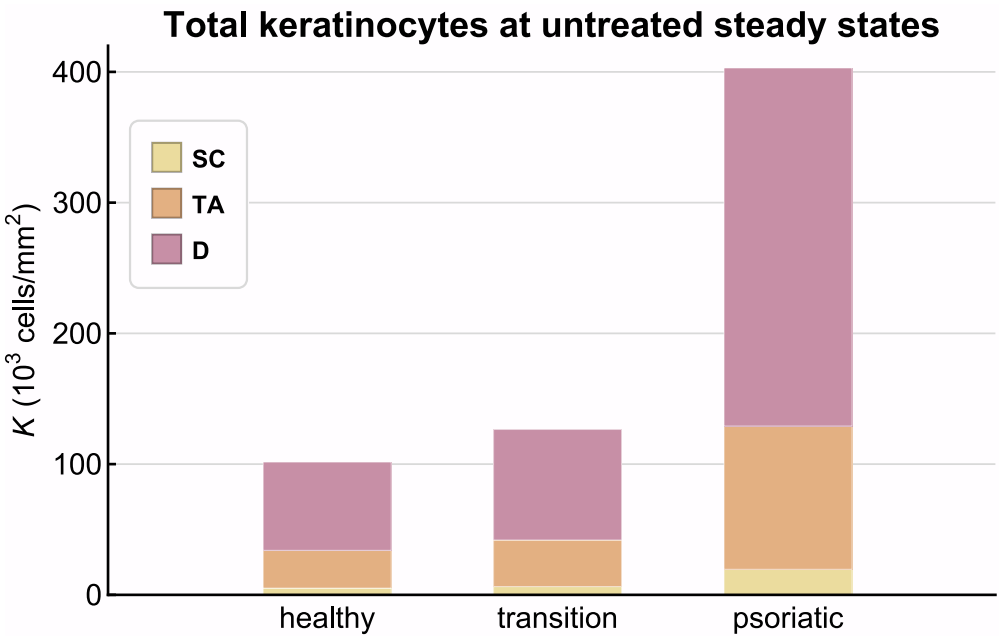
Cell concentration of the keratinocyte populations across the three positive untreated steady states. Stacked bars show the steady-state density (*K*, in 10^3^ cells/mm^2^) of stem cells (SC), transit-amplifying cells (TA), and differentiated cells (D) calculated from the model for the healthy, transition, and psoriatic states.

Two of these equilibria are stable. The one with lower keratinocyte density represents a previously affected site that remains clinically clear without treatment. Throughout this study, we use *healthy* (*H*) as shorthand for this clinically resolved state in a patient with a history of plaque psoriasis. The other stable equilibrium has a higher keratinocyte density and represents an established plaque. The extended system therefore retains the bistability of the Shmarov model [12]. Since multistability is not a general property of psoriasis models [11], verifying that both stable outcomes were preserved was necessary to examine how local immune memory influences the course between them.

The third equilibrium is unstable and has an intermediate keratinocyte density. We refer to it as the *transition state*. Each cell population and mediator has a particular density or concentration at this equilibrium, which we call its *transition-state level*. These values provide a reference for assessing how far individual components have declined by the time treatment is withdrawn.

### 2.2 Simulated IL-23 treatment and subsequent relapse

In order to simulate how the extended model and the newly added TRM cell compartments affect disease relapse, we simulated the model’s behaviour after guselkumab treatment.

Figures 4 and 5 demonstrate that the model meets both central requirements: sustained remission during treatment and delayed relapse after withdrawal. Total keratinocyte density (*K*) fell during guselkumab treatment and remained low with maintenance dosing every 8 or 16 weeks. On the other hand, in case of withdrawal at week 28, *K* remained near its treated level for approximately three months, and most of the subsequent rise toward the untreated psoriatic level occurred over the next six weeks. At withdrawal in week 28, all nine variables retained from the Shmarov model were below their respective transition-equilibrium levels in the extended model, ranging from 83.8% of that level for *T* to 94.5% for *D*.

**Figure 4:**
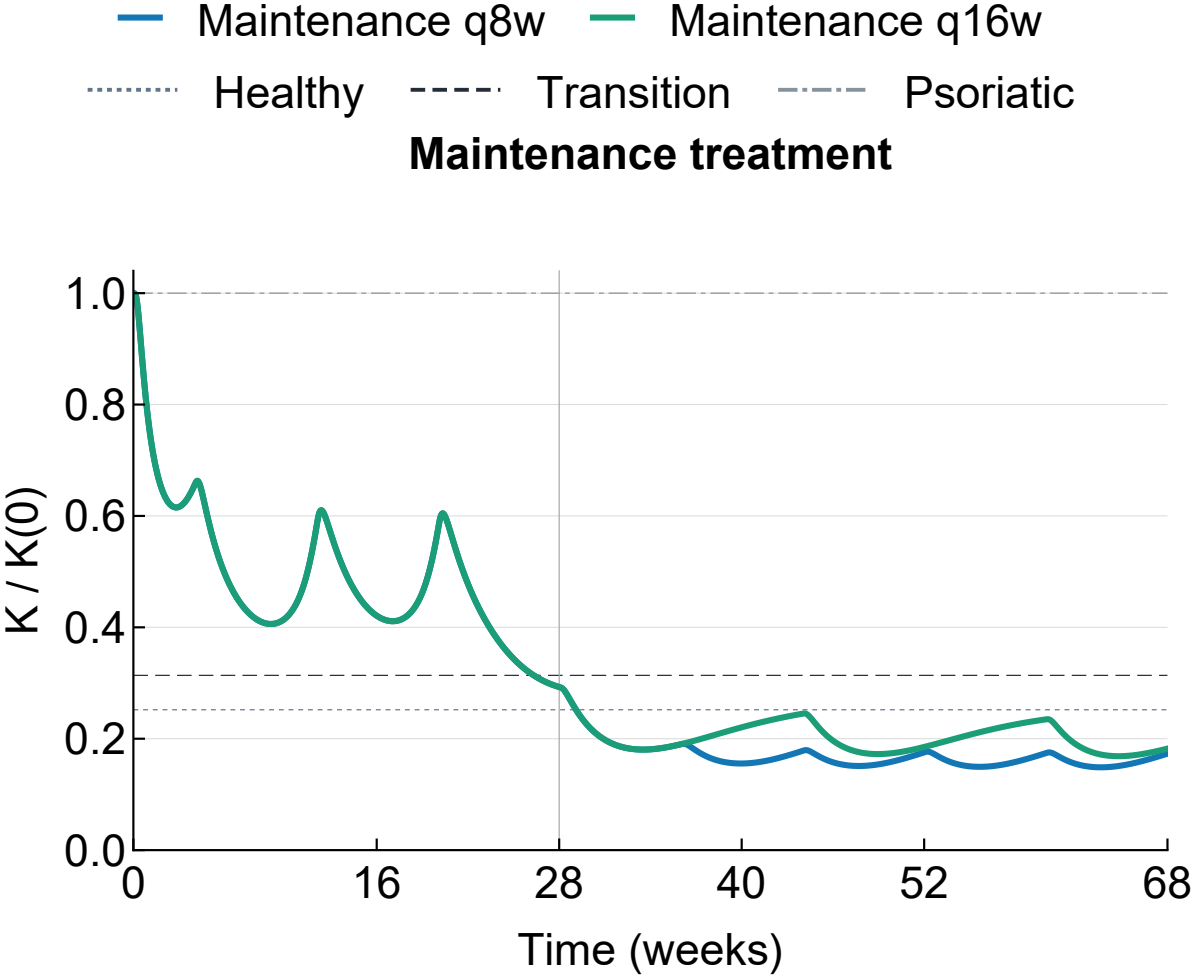
Remission induced by modeled guselkumab treatment and maintenance. The total keratinocyte density upon treatment falls below the transition state (dashed line) and remains low with both the 8 week (solid blue line) and 16 week (solid teal line) maintenance regimen. Total keratinocyte density is shown as a fraction of its pretreatment value, *K*(*t*)*/K*(0).

**Figure 5:**
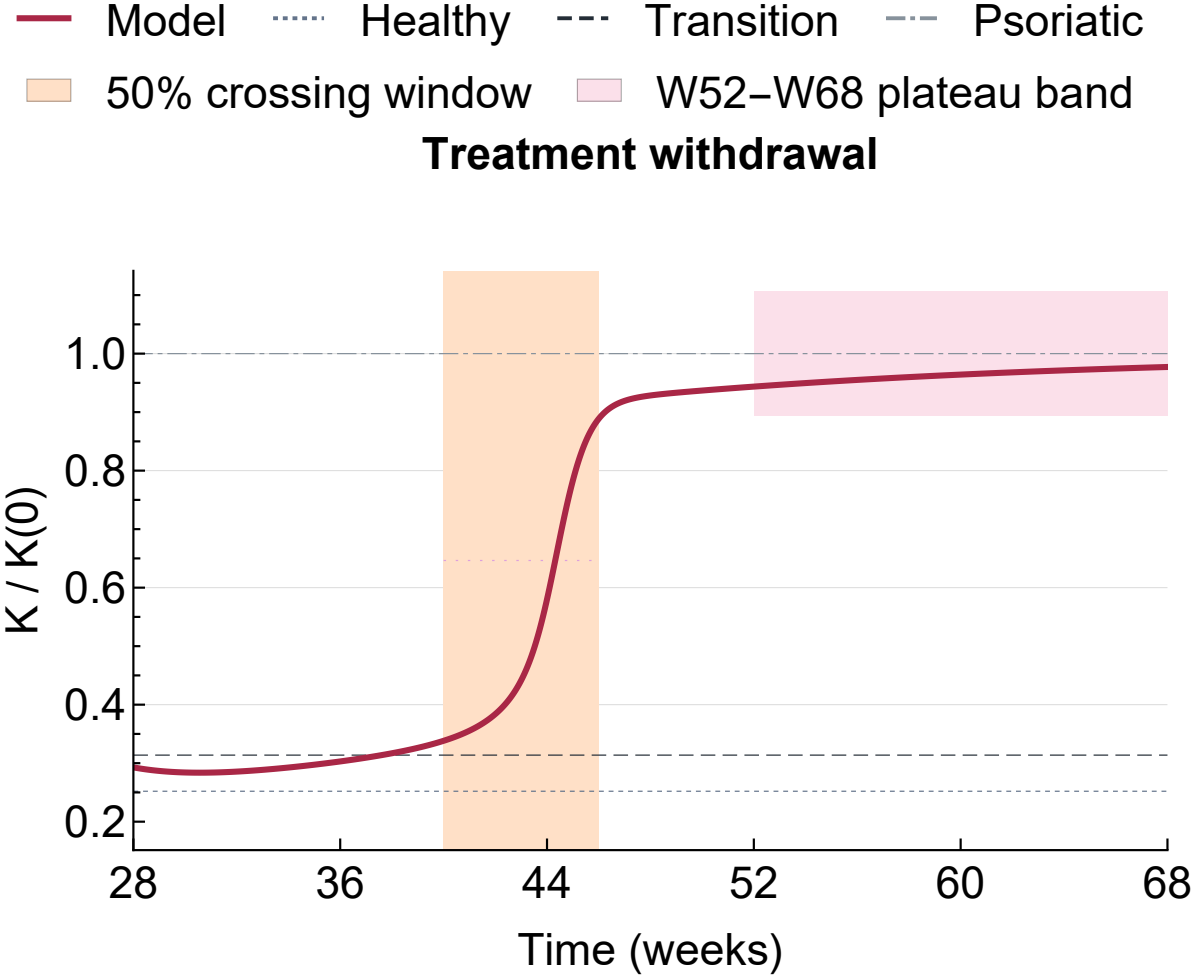
Relapse after treatment cessation. Upon cessation of treatment, the keratinocyte density (solid red line) remains close to the treated endpoint for approximately 3 months, after which it rises rapidly towards the psoriatic state (dash-dotted line). The orange shading indicates the target window for reaching 50% relapse. Total keratinocyte density is shown as a fraction of its pretreatment value, *K*(*t*)*/K*(0).

Figure 6 shows how circulating guselkumab, IL-23, and the T-cell populations changed alongside keratinocyte density during maintenance treatment and after withdrawal. The modeled psoriasis-prone TRM population (*Q* + *A*) changed little during the first weeks of treatment and then declined steadily under continued maintenance dosing (Figure 7).

**Figure 6:**
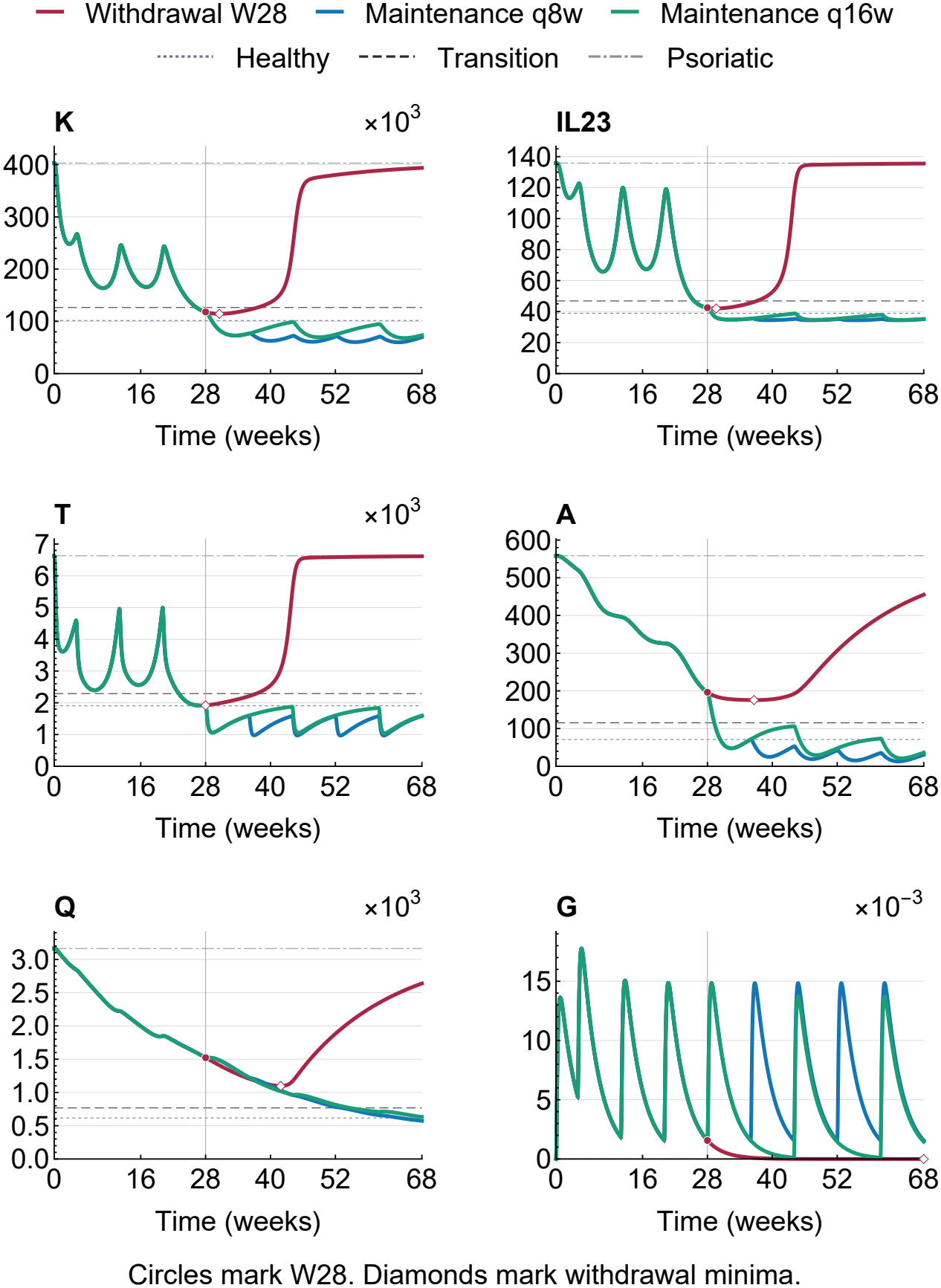
Simulated dynamics of epidermal, treatment related and T-cell compartments. Circulating guselkumab (*G*) reaches its first-dose peak at 5.5 days, consistent with the time to peak serum concentration reported by the FDA after a single subcutaneous injection in healthy volunteers [15]. Trajectories following the initial 28-week treatment depict withdrawal (solid red line), 8-week maintenance (solid blue line), and 16-week maintenance (solid teal line).

**Figure 7:**
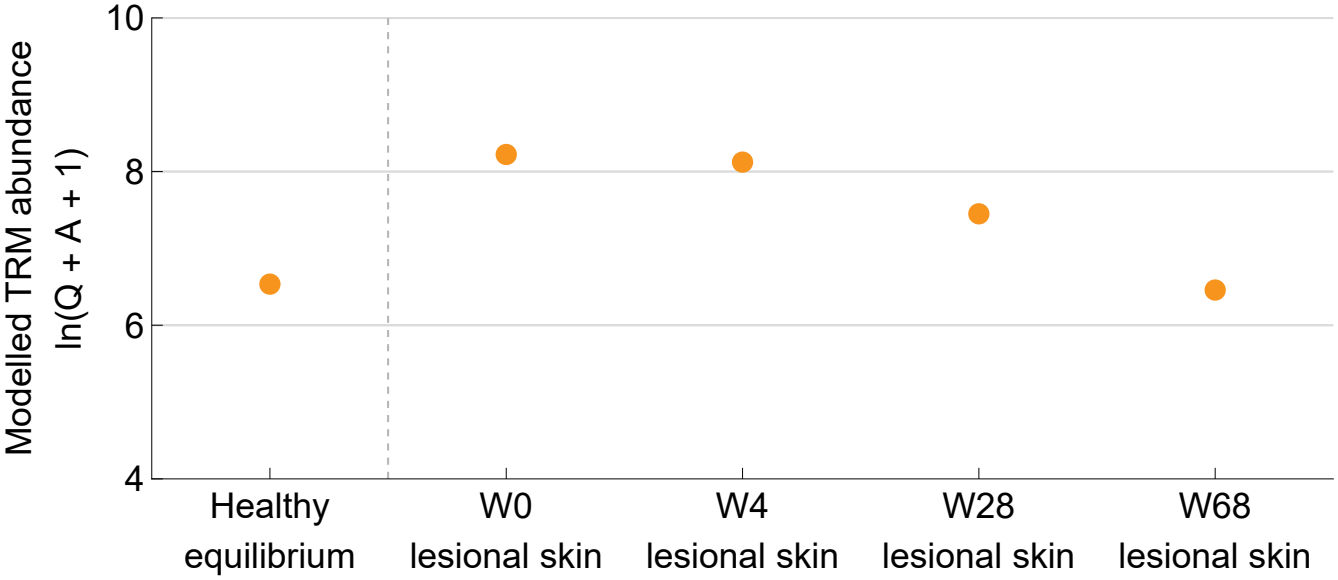
Modelled TRM abundance (*Q*+*A*) at the healthy equilibrium and during guselkumab treatment. The GUIDE counts of lesional CD8^+^ TRM in super-responders (Fig. 3E in [13]) informed only the qualitative shape of this time course; they describe a differently composed population and are not directly comparable with *Q* + *A* in our model.

Longitudinal TRM measurements during guselkumab treatment are available from the GUIDE trial, which reported lesional CD8^+^ TRM counts in super-responders, that is, patients with PASI 0 at weeks 20 and 28 [13]. These counts followed a qualitatively similar course, with little change by week 4 and a sustained decline thereafter, and we used them only as a guide to the shape and time scale of the decline. They cannot, however, be compared one-to-one with *Q* + *A*. GUIDE counted CD8^+^ T cells expressing CD103 and/or CD49a, that is, CD8^+^ TRM regardless of their specificity, effector function or activation state. The modeled population *Q* + *A*, in contrast, represents only the psoriasis-prone subset, includes CD4^+^ as well as CD8^+^ cells, and is divided into quiescent and activated states. A total count of this kind can be made up of very different proportions of psoriasis-prone and other TRM, and of quiescent and activated cells, and these proportions can shift during treatment. The relative decline in the modeled TRM population therefore need not match that observed in GUIDE. Under the reference parameterization, the modeled population declined more slowly than the GUIDE counts. Importantly, delayed autonomous relapse was also reproduced with an alternative parameter set that more closely captured the relative decline in TRM abundance observed in GUIDE (Supplementary material, Section 5). Thus, delayed autonomous relapse in the model does not require a slower decline in TRM abundance than that observed in GUIDE.

The number of T-cells is 1904.61 in the healthy steady state and 6630.09 in the lesional state. In these same equilibrium states, the number of active TRMs is 71.02 and 558.20, while the number of quiescent TRMs is 616.72 and 3163.66, respectively. These cell counts, and the changes between the two states, are approximately consistent with the findings described in Section 4.1. Direct comparison is, however, limited by the fact that the healthy equilibrium in our model represents clinically resolved skin at a previously affected site in a patient with psoriasis, whereas healthy controls in the literature generally refer to individuals without psoriasis.

The values of the steady states can be found in the Supplementary material.

### 2.3 Counterfactuals

To test whether the non-TRM components of the post-treatment state can independently drive relapse, we constructed a counterfactual control in which the quiescent (*Q*) and activated (*A*) TRM cell compartments were reset to their healthy steady state values at week-28. All other state variables, including residual guselkumab, were left unchanged. As shown in Figure 8, the system fails to relapse and the keratinocyte density stays under the transition level. These dynamics demonstrate that the remaining week-28 state variables are insufficient to drive relapse when both TRM compartments are restored to their healthy equilibrium values.

**Figure 8:**
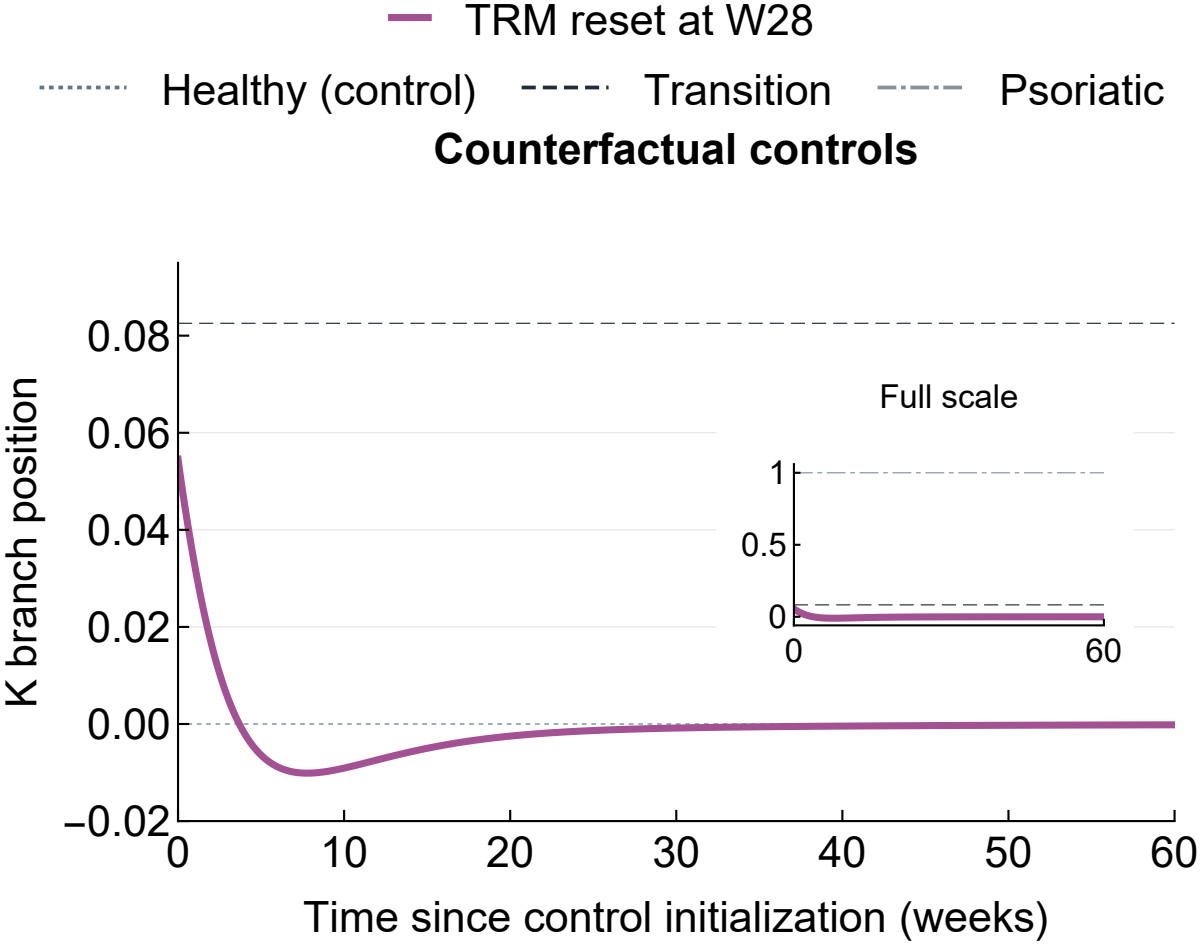
Counterfactual controls for TRM-dependent relapse. The matched TRM-reset control (solid purple line) starts from the modeled week-28 post-treatment endpoint. After the week-28 TRM reset, *K* approaches its healthy equilibrium value and remains below its transition level throughout the 60-week follow-up. The *K*-branch position expresses the keratinocyte state relative to the healthy (0) and psoriatic (1) stable equilibria.

To investigate the contribution of residual guselkumab to the duration of post-treatment quiescence, we performed a second counterfactual simulation. Starting from the same week-28 post-treatment state, we instantaneously removed all remaining guselkumab by setting both drug compartments to zero (*G* = *GD* = 0), while preserving all eleven biological state variables at their week-28 values. No further doses were administered in either simulation.

As shown in Figure 9, relapse occurred in both simulations, but substantially earlier following the instantaneous removal of guselkumab. We defined the end of the quiet period as the first time at which keratinocyte density had recovered 10% of the difference between its week-28 value and its untreated psoriatic equilibrium value. This threshold was reached 5.92 weeks after withdrawal in the absence of residual drug and 13.34 weeks after withdrawal under natural drug clearance. Thus, for the reference parameter set, instantaneous removal of residual guselkumab shortened the quiet period by 7.42 weeks, corresponding to a 55.6% reduction relative to the standard withdrawal simulation.

**Figure 9:**
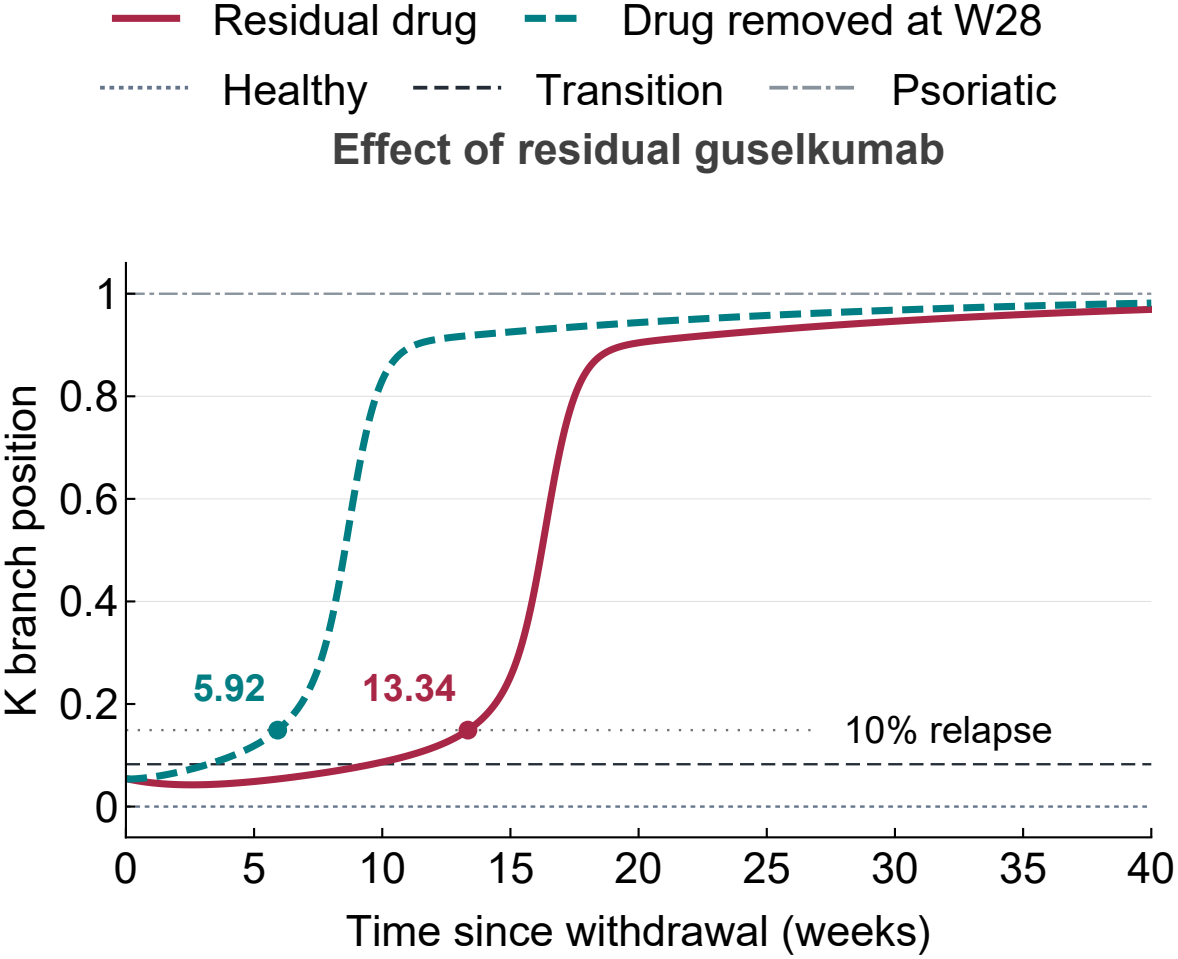
Effect of residual guselkumab on the timing of relapse. The standard withdrawal simulation (solid red line) is compared with a counterfactual simulation in which both guselkumab compartments were set to zero at week 28 (dashed teal line). All biological state variables were identical at the start of the two simulations. Coloured markers indicate the first upward crossing of the 10% relapse threshold, with the corresponding times given in weeks after withdrawal. The *K*-branch position expresses keratinocyte density relative to the healthy (0) and psoriatic (1) stable equilibria.

Taken together, the first two counterfactual simulations distinguish the contribution of persistent TRM memory to the occurrence of relapse from the contribution of residual guselkumab to its timing. Restoring the TRM compartments to their healthy equilibrium values prevented relapse throughout the simulated follow-up, whereas removing residual guselkumab accelerated its onset. Importantly, a quiet period of nearly six weeks persisted even in the complete absence of residual drug, indicating that the intrinsic dynamics of the biological system also contribute to the delayed onset of relapse.

We next investigated whether residual TRM populations retain a functional role when they are no longer sufficient to drive autonomous relapse. To this end, we extended treatment by administering a fifth dose of guselkumab at week 28 and withholding the subsequent dose at week 36. Under these conditions, keratinocyte density approached its healthy equilibrium value without spontaneous relapse. At week 44, keratinocyte density was approximately 97% of its healthy equilibrium value, while the quiescent and activated TRM populations remained at approximately 157% and 150% of their respective healthy equilibrium values.

Starting from this week-44 state, we applied a transient immune stimulus by increasing the dendritic cell activation rate *dc*_act_ by 40% for seven days, after which its basal value was restored. To isolate the contribution of residual TRM memory, we repeated the simulation after resetting both TRM compartments to their healthy equilibrium values while preserving all other week-44 state variables. As an additional control, we applied the same stimulus directly to the healthy equilibrium.

As shown in Figure 10, the transient stimulus induced relapse in the original week-44 post-treatment state. In contrast, both stimulated controls exhibited only a transient increase in keratinocyte density followed by a return towards the healthy equilibrium. Thus, residual TRM populations increased susceptibility to externally triggered relapse even when they were insufficient to drive autonomous relapse.

**Figure 10:**
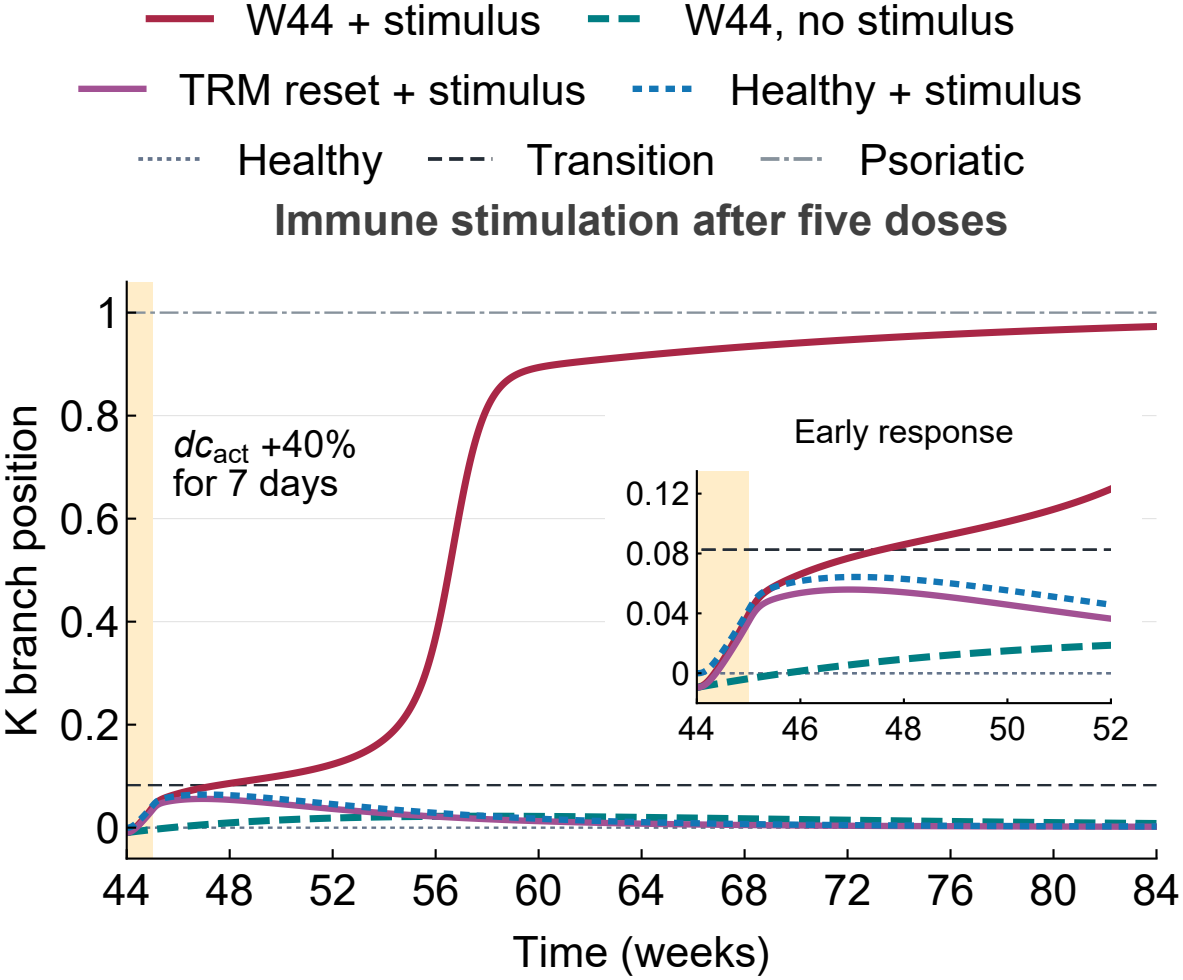
Effect of transient immune stimulation after five doses of guselkumab. The shaded interval indicates a seven-day, 40% increase in *dc*_act_ starting at week 44. The stimulated post-treatment trajectory (solid red line) is compared with the unstimulated trajectory (dashed teal line), a stimulated control in which both TRM compartments were reset to their healthy equilibrium values at week 44 (solid purple line), and a stimulated control starting from the healthy equilibrium (dashed blue line). The inset shows the early response to stimulation. The *K*-branch position expresses keratinocyte density relative to the healthy (0) and psoriatic (1) stable equilibria.

### 2.4 Robustness

We assessed local robustness by varying each of the 38 continuous parameters in the model equations and dosing regimen by *±*0.1%, one at a time, yielding 76 perturbed parameter sets. Preservation of the complete treatment–relapse phenotype required all of the following:

- **Bistability:** exactly three untreated equilibria, comprising two stable states and one unstable transition state, in the strictly positive biological interior with both drug states equal to zero.
- **Treatment response:** at week 28, all nine assessed readouts (SC, TA, D, DC, T, IL_17*/*22_, total IL_23_, TNF*_α_* and GF) had to lie below their corresponding transition-equilibrium values.
- **Quiet period:** the first upward crossing of 10% relapse had to occur between 4 and 16 weeks after the withdrawal-analysis origin at week 28.
- **Relapse duration:** the subsequent increase from 10% to 90% relapse had to take at most 8 weeks.

Relapse was defined as [*K*(*t*) *− K*(28)]*/*[*K*_psoriatic_ *− K*(28)], where *K* = SC + TA + D and time is measured in weeks. Each simulation started from its own perturbed psoriatic equilibrium and used its own equilibrium references.

Bistability was retained in all 76 perturbations. At week 28, all nine assessed variables were below their respective transition-equilibrium values in 46/76 cases. The quiet-period criterion was met in 20/76 cases, and the relapse-duration criterion in 31/76.

Parameter-dependent loss of the desired behavior was also reported in the supplementary sensitivity analysis of Shmarov et al. [12]. Their analysis considered all 256 combinations of upward and downward rounded values for eight selected parameters: bistability persisted in 200 combinations, while the remaining 56 had a single positive equilibrium. Their simultaneous rounding perturbations and bistability criterion differ from our single-parameter perturbations and combined treatment–relapse criteria, so the success rates are not directly comparable. In the present analysis, incomplete retention of the full phenotype identifies limits to the robustness of the treatment response and relapse timing, while the underlying bistable structure remains intact in every tested case.

This limitation should, however, be interpreted in light of how the treatment–relapse phenotype was defined. A trajectory could fall outside a prescribed timing window and still show the qualitative pattern that the criterion was intended to capture: a quiet interval followed by a steep rise in keratinocyte density. At week 28, remission required all nine readouts to fall below their respective transition-equilibrium values, so even a small change in one readout near its threshold could change the classification. The apparent sensitivity of relapse duration likewise depended on where we placed the start and end of the rise. Of the 46 runs that met the week-28 criterion, 25 reached 90% relapse by week 68. In these runs, the 10–90% rise took 6.0–11.2 weeks, yet the central 25–75% rise consistently took about two weeks (1.9–2.3 weeks). About 80% of the difference between the longest and shortest 10–90% rises accrued during the early 10–25% phase. Thus, including the slow onset in our definition of relapse duration accounted for much of the observed spread, while the central rise remained rapid.

## 3 Discussion

This study provides a numerical demonstration of possibility for psoriasis relapse driven by persistent TRM memory. Upon treatment withdrawal, the model exhibits a prolonged interval of low inflammatory activity followed by relatively rapid recurrence, without an additional external stimulus. This occurs even after the epidermal and cytokine variables have fallen below their respective values at the untreated transition equilibrium. The central implication is that substantial suppression of visible disease processes can coexist with a residual cellular state capable of sustaining later recurrence.

A key distinction between our model and the baseline model of Shmarov et al. [12] concerns the conditions under which spontaneous relapse remains possible. In the baseline model, once all nine cell and mediator variables governing the inflammatory and epidermal dynamics fall below their respective transition-equilibrium values, the system cannot return to the psoriatic equilibrium without renewed external stimulation. This follows from the cooperative structure of the underlying equations, which ensures that the region bounded from above by the transition equilibrium is positively invariant.

In our extended model, the values of these nine variables alone do not determine whether the system lies in the basin of attraction of the healthy equilibrium. At week 28, all nine variables retained from the baseline model were below their respective transition-equilibrium values in the extended system, whereas the quiescent and activated TRM populations remained at approximately 199% and 170% of their corresponding transition-equilibrium values, respectively. The persistence of these elevated memory populations allows inflammatory activity to recover without renewed external stimulation. Consistent with this interpretation, in the first counterfactual simulation, resetting both TRM compartments to their healthy equilibrium values prevented relapse throughout the simulated follow-up.

The second counterfactual simulation provides further insight into the origin of the delayed relapse. Although residual guselkumab substantially prolonged the quiet period, instantaneous drug removal at week 28 still left nearly six weeks of quiescence before the onset of relapse. This finding suggests that, within the model, delayed recurrence can arise from the intrinsic dynamics of the post-treatment biological state, with residual drug exposure further extending the duration of remission.

The third counterfactual experiment highlights a further role of persistent TRM populations. Local immunological memory can remain functionally relevant even when it is no longer sufficient to drive autonomous relapse. Following an additional dose of guselkumab at week 28, a transient immune stimulus applied at week 44 induced relapse in the presence of elevated post-treatment TRM populations. Crucially, the same stimulus failed to induce relapse when both TRM compartments were restored to their healthy equilibrium values immediately before stimulation, with all other state variables left unchanged. These findings suggest that the gradual depletion of TRM populations during treatment may lead to a loss of the capacity for autonomous relapse while increased susceptibility to externally triggered recurrence persists.

This distinction is particularly important when interpreting sustained remission following treatment withdrawal. In vivo, clinically resolved skin is exposed to intermittent immune stimuli, represented in our model by transient increases in dendritic cell activation. Once such a stimulus induces a return to the psoriatic state, the stability of the psoriatic equilibrium allows inflammatory activity to persist after the stimulus has ceased. Consequently, convergence to the healthy equilibrium under constant basal stimulation represents sustained remission in the absence of further immune challenges and does not imply permanent cure.

Clinical observations from the VOYAGE 2 trial provide further context for the time scale of delayed relapse reproduced in our model. In a post hoc analysis, Kirby et al. [16] reported median times of 11.0 and 16.3 weeks from treatment withdrawal to PASI *≥* 1 in two patient subgroups receiving the same four-dose guselkumab regimen as in our simulations and achieving a PASI90 response with an absolute PASI below 1 at week 28. Although this clinical endpoint cannot be directly equated with our keratinocyte-based relapse measure, the observed time scales are consistent with the prolonged quiet period reproduced in our simulations.

The model does not establish that this is the unique mechanism of human psoriasis recurrence. Our simulations show how TRM cells retained during remission can drive renewed inflammation without an additional external trigger. Other mechanisms could potentially produce a similar clinical course, either independently or in combination with TRM cells. How often this specific mechanism contributes to relapse in patients remains an open question.

The interpretation is limited by the available calibration data. Longitudinal TRM measurements do not distinguish the functional *Q* and *A* compartments; moreover, the keratinocyte relapse profile was specified using synthetic targets. Reproducing its timing is therefore a calibration result, not independent validation of a clinical prediction. The parameterization demonstrates that the proposed behavior is possible, but does not establish unique biological rate estimates. The functional TRM compartments, combined cytokine variable and phenomenological feedback terms also limit conclusions about specific cellular subsets and molecular pathways.

One limitation inherited from the model of Shmarov et al. [12] is that even basal keratinocyte proliferation requires inflammatory cytokine signaling. The model therefore lacks a mechanism to sustain epidermal homeostasis in the absence of this signal. During simulated maintenance therapy with guselkumab, suppression of the signal lowers keratinocyte density below its untreated healthy equilibrium value. Extending the model to include cytokine-independent basal renewal is beyond the scope of this work.

Finally, the distinction between existence and robustness is equally important. Bistability persisted in every tested case, while treatment response and relapse timing were sensitive to some parameter changes. Such sensitivity may be relevant to the interindividual variability observed in clinical practice. Guselkumab treatment is highly effective, but the time to relapse following treatment withdrawal varies among patients [16] and may be influenced by both internal and external factors. In the future, our model could be used to integrate potential clinical biomarkers, such as serum guselkumab concentrations and skin cytokine expression profiles. The latter could be obtained through minimally invasive techniques, such as tape-stripping transcriptomics or proteomics. Integration of these biomarkers could facilitate the development of a predictive model for individualised dosing regimens.

## 4 Methods

### 4.1 Biological basis and estimation of TRM cell numbers

To capture the relapsing nature of psoriatic plaques, we model the epidermis and upper dermis over a skin surface area of 1 mm^2^. Both layers are included because TRM cells are present in the epidermis as well as the dermis. Following the baseline model of Shmarov et al. [12], cell densities are expressed per unit of skin surface area, with cell numbers integrated over the depth of the modelled tissue.

We reviewed the literature to estimate TRM cell densities in human skin. As the definition of TRM cells varies across studies, we considered both CD8+ and CD4+ TRM cells that express either CD69+ or CD103+ markers [17]. We found that in human psoriasis skin samples, around 50% of the epidermal CD8+ T cells co-expressed TRM markers [3, 18]. In the case of CD4+ TRM cells the data was more scattered, but based on several studies we can state that CD4+ TRM cells in psoriatic skin, mostly in the dermis represent around 20% of total CD4+ T cells [14, 19].

We also reviewed the literature to estimate T cell densities in healthy and psoriatic human skin. Based on several studies, the approximation for total T cell numbers varies greatly, ranging between 3.500 – 35.000 T cells per mm^3^ [20–22]. In the case of psoriatic skin, the number of T cells and TRM cells may increase by a factor of 2 to 20 compared with healthy skin [3, 23].

### 4.2 Mathematical model

The baseline model by Shmarov et al. [12] consisted of 10 equations and 27 parameters. The process of extending the model was carried out in several steps. First, the properties and interactions of TRM cells had to be gathered in order to formulate the differential equations and integrate them into the system. Furthermore, the type of therapy and the treatment regimen to be used for investigating remission were selected. For these interactions, we sought data regarding cell counts and serum levels, which allowed us to establish conditions for the parameter estimation process.

Following the baseline model, we employed Hill functions to help capture activating interactions, extending this formulation to characterize drug-mediated IL-23 inhibition.

The Hill functions have the following form:

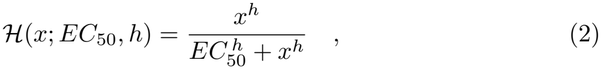

where *x* is the corresponding variable, *EC*_50_ is the half maximal effective concentration and *h* is the Hill coefficient, determining the steepness of the sigmoid curve. The newly added Hill functions were calibrated during the parameter search, and are shown in the Supplementary material.

IL-23 inhibition is represented with a down-regulatory Hill function through an effective IL-23 variable. Both the replenishment flux of quiescent TRM cells and the activation contain up-regulatory Hill functions acting as stimulatory effects of the effective IL-23 signal.

In the model, the activation rate *dc*_act_ represents the immune stimulus (see Figure 1), with a baseline value in the resting state. Shmarov et al. investigated the onset of psoriasis by increasing this rate [12]. In our reference treatment and withdrawal simulations, *dc*_act_ remained at its basal value throughout, allowing us to investigate autonomous relapse without additional external stimulation. In a separate counterfactual experiment, we investigated susceptibility to externally triggered relapse following an additional dose of guselkumab. Starting at week 44, we increased *dc*_act_ by 40% for seven days before restoring its basal value. The duration of the stimulus follows the approach used by Shmarov et al. [12] to model disease flares.

Following Shmarov et al. [12], time is measured in days, cell densities are expressed in cells/mm^2^, and cytokines and growth factors are represented in arbitrary units (a.u.). The newly introduced TRM compartments *Q* and *A* follow the same density convention as *T*. The guselkumab compartments *GD* and *G* are expressed in scaled exposure units.

Parameter estimation for the extended model was implemented in Python. Methodology of the parameter search is detailed in the Supplementary material. We used Mathematica to solve the ODE system, visualize all solution curves shown in Section 2 and determine the equilibria and their stability [24].

### 4.3 Data guiding parameter fit

Guidance on the TRM time course was taken from lesional-skin CD8^+^ TRM counts in the super-responder cohort of the GUIDE trial [13], with pretreatment lesional skin as the reference. Values digitized from Figure 3E of [13] are reported on the ln(count + 1) scale. Exponentiating their differences from baseline gave approximate relative values of 1.00, 0.35, and 0.10 at weeks 4, 28, and 68, respectively. After little change by week 4, the decline was approximately linear on the logarithmic scale, consistent with an approximately exponential decrease during continued treatment.

These counts are not observations of a model variable. They cover all CD8^+^ cells with a TRM phenotype, whereas *Q* + *A* represents the psoriasis-prone subset, including its CD4^+^ cells, in two functional states (Section 2.2). We therefore used the relative values only as soft guidance on the shape and time scale of the decline. In the parameter search, these values entered the weighted objective as one-sided upper bounds on (*Q*(*t*) + *A*(*t*))*/*(*Q*(0) + *A*(0)) (Supplementary material). The bounds were weighted against the other criteria rather than enforced, and the reference parameter set lies above them at weeks 28 and 68; that is, the modeled subset declines more slowly than the GUIDE counts (Section 2.2). The model does not prescribe an exponential TRM trajectory; the decline of *Q* + *A* follows from the ODE dynamics.

Our reference withdrawal simulation followed the dosing schedule of the VOYAGE 2 withdrawal arm, with guselkumab administered at weeks 0, 4, 12, and 20 and the scheduled week-28 dose withheld [25].

To guide calibration of post-treatment relapse for *K* = *SC* + *TA* + *D*, we assumed that treatment would bring total keratinocyte density close to its symptom-free level by week 28. After withdrawal at week 28, we expected it to remain near that level for about three months, with most of the subsequent rise toward the untreated psoriatic level occurring within six weeks.

We note that here, *K* denotes keratinocyte density at a single skin site, whereas the Psoriasis Area and Severity Index (PASI) combines the extent and clinical severity of lesions across four body regions. We therefore specified the six-week interval as a calibration target for local keratinocyte recovery toward the psoriatic state and did not fit the *K* trajectory to longitudinal PASI data.

### 4.4 Existence and stability of positive equilibria

We determined the equilibria of the untreated model by setting both drug compartments to zero (*G* = *GD* = 0) and solving the steady-state equations for the 11 biological variables. At equilibrium, the other ten biological variables can be expressed in terms of the growth factor level *GF*. This reduces the system to a single polynomial equation in *GF*.

With the polynomial coefficients represented as exact rational numbers, we used the Wolfram Language function CountRoots to determine the total number of positive real roots. We isolated each root in a separate interval and substituted it back into the steady-state equations, retaining only solutions for which all biological variables were positive.

For each such equilibrium, we determined local stability by applying the Routh criterion to the Jacobian of the full 13-variable model. We used interval arithmetic to verify the number of unstable directions at each equilibrium.

## Data availability

This study used only previously published data, which are available in ref. [13].

## Code availability

The Wolfram Language scripts used to generate and verify the reported results are available to the editors and reviewers via a private Zenodo link provided with the submission.

## Acknowledgments

MN and NJ were supported by Project No. 152347, funded by the Ministry of Science and Technology of Hungary through the National Research, Development and Innovation Fund under the STARTING_25 funding scheme.

## Author contributions

Conceptualization of the medical and biological hypothesis: RG and LA. Literature review: LA, NJ and MN. Methodology and model development: NJ, MN and FAB. Mathematical supervision: GR. Parameter search: NJ. Writing of the original draft: NJ, LA and MN. Review and editing of the manuscript: all authors. Project administration and funding acquisition: NJ.

## Competing Interests

The authors have no competing interests to declare.

## Notes

### Competing Interest Statement

The authors have declared no competing interest.

