## Supplementary material for "TRM-inclusive mechanistic modeling of delayed-onset psoriasis relapse after guselkumab withdrawal"

#### 1 The extended model

We introduce the following Hill function to represent sigmoidal activation and drug-response relationships:

$$\mathcal{H}(x; EC_{50}, h) = \frac{x^h}{EC_{50}^{\,h} + x^h}. \tag{1}$$

Specific Hill functions will be defined later as we detail the individual mechanisms of the model, with $H^+$ denoting stimulatory (activating) effects and $H^-$ denoting inhibitory (repressive) effects. Additionally expressions of the form $\textit{base-rate} + \textit{transition-rate} \cdot H$ represent transition switches in the equations.

Guselkumab exposure is represented by an absorption depot ($GD$) and an active drug compartment ($G$). Its inhibition of IL-23 signaling [1] is described through an effective IL-23 variable:

$$\begin{aligned}
\frac{\mathrm{d}GD}{\mathrm{d}t} &= dose_{\text{amt}} \cdot u_{\text{gus}}(t) - gd_{\text{abs}} \cdot GD, \\
\frac{\mathrm{d}G}{\mathrm{d}t} &= gd_{\text{abs}} \cdot GD - g_{20} \cdot G, \\
H^-_{eff} &= (1 - \mathcal{H}(G; \frac{1}{g_{bind}}, h_{eff})), \\
IL_{23,\text{eff}} &= IL_{23} \cdot H^-_{eff}.
\end{aligned} \tag{2}$$

Here, $u_{\text{gus}}(t)$ consists of unit-height, one-day pulses at the scheduled injection times. Drug compartments use scaled exposure units, and $dose_{\text{amt}}$ is the depot-input amplitude in exposure units per day. The coefficient $g_{\text{bind}}$ controls effective neutralization; IL-23 production and clearance retain their baseline equations.

Evidence that IL-23 supports resident type-17 T-cell maintenance motivates an IL-23-sensitive representation of TRM replenishment and activation [2]. The two Hill responses to effective IL-23 are given by

$$
\begin{aligned}
H_{rep}^{+} &= \mathcal{H}(IL_{23,\text{eff}}; EC_{rep}, h_{rep}), \\
H_{act}^{+} &= \mathcal{H}(IL_{23,\text{eff}}; EC_{act}, h_{act}).
\end{aligned}
\tag{3}
$$

$$
\begin{aligned}
R_Q &= q_{\text{recruit}} \cdot H_{rep}, \\
W &= w_0 + w_{act} \cdot H_{act}.
\end{aligned}
\tag{4}
$$

The two-state representation and these specific response functions are modelling assumptions.

Replenishment ($R_Q \cdot T$) transfers cells from $T$ to $Q$; the same flux is therefore subtracted from the $T$-equation, where $IL_{23}$ is also replaced by $IL_{23,\text{eff}}$. Activation ($W$) combines a background rate $w_0$ with an IL-23-dependent contribution. Activated cells return to quiescence at rate $a_{2q}$, giving

$$
\begin{aligned}
\frac{\mathrm{d}Q}{\mathrm{d}t} &= R_Q \cdot T + a_{2q} \cdot A - W \cdot Q - q_{20} \cdot Q, \\
\frac{\mathrm{d}A}{\mathrm{d}t} &= W \cdot Q - (a_{2q} + a_{20}) \cdot A,
\end{aligned}
\tag{5}
$$

where $q_{20}$ and $a_{20}$ are the respective loss rates. This bilateral interplay is highlighted green on Figure 1.

Activated TRM cells contribute $a_{2il17} \cdot A$ to IL-17/IL-22 production and $a_{2tnf} \cdot A$ to TNF$\alpha$ production. These terms couple TRM activation back to the inflammatory system; quiescent cells have no direct cytokine output in this representation.

The equations for $SC$, $TA$, and $D$ use the combined cytokine signal $C = IL_{17/22} + TNF_{\alpha}$.

We also define $H_{growth}^{+}$ for the equation of dendritic cells for notational continuity. This does not change the equation mathematically,

$$
H_{growth}^{+} = \mathcal{H}(GF; \sqrt[n]{dc_{kp}}, n). \tag{6}
$$

The resulting complete ODE system and the model diagram containing all compartments and established background mechanisms is presented below.

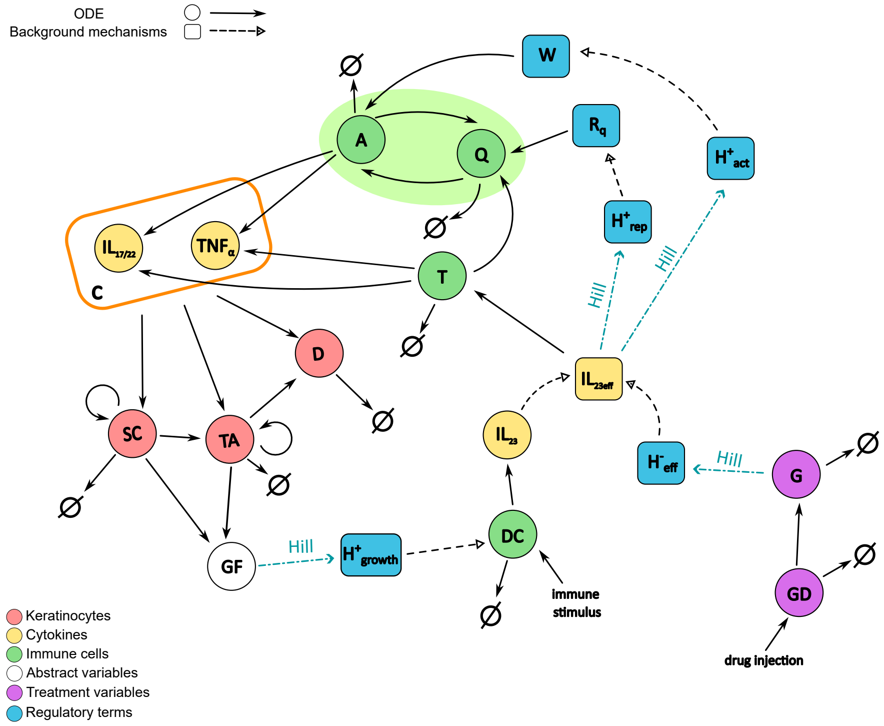


Figure 1: **The detailed model diagram of the extended system.** The keratinocyte equations use the combined cytokine signal $C = IL_{17/22} + TNF_\alpha$. The activated and quiescent TRM cell populations are denoted by $A$ and $Q$, respectively. $GD$ is the absorption depot for guselkumab, $G$ is the active drug compartment and $IL_{23\text{eff}}$ captures the effective IL-23 signal remaining after guselkumab neutralisation. $H^+$ denotes stimulatory, $H^-$ inhibitory Hill functions, $R_Q$ the replenishment rate and $W$ the activation rate of TRMs. The remaining compartments are derived from the baseline model [3].

Combining the baseline model with the mechanisms introduced above gives a thirteen-dimensional ODE system. Time is measured in days; all auxiliary quantities retain their preceding definitions.

$$
\begin{aligned}
\frac{\mathrm{d}SC}{\mathrm{d}t} &= sc_2 \cdot C \cdot SC - sc_{20} \cdot SC^p - b_{ap} \cdot SC, \\
\frac{\mathrm{d}TA}{\mathrm{d}t} &= C \cdot (sc_{2ta} \cdot SC + ta_2 \cdot TA) - ta_{20} \cdot TA^p - b_{ap} \cdot TA, \\
\frac{\mathrm{d}D}{\mathrm{d}t} &= ta_{2d} \cdot C \cdot TA - d_{20} \cdot D^p - (b_{ap} + d_{\mathrm{desq}}) \cdot D, \\
\frac{\mathrm{d}DC}{\mathrm{d}t} &= dc_{\mathrm{act}} + dc_{vm} \cdot H_{growth} - (dc_{20} + b_{ap}) \cdot DC, \\
\frac{\mathrm{d}T}{\mathrm{d}t} &= t_2 \cdot IL_{23,\mathrm{eff}} - (t_{20} + b_{ap}) \cdot T - R_Q \cdot T, \\
\frac{\mathrm{d}Q}{\mathrm{d}t} &= R_Q \cdot T + a_{2q} \cdot A - W \cdot Q - q_{20} \cdot Q, \\
\frac{\mathrm{d}A}{\mathrm{d}t} &= W \cdot Q - (a_{2q} + a_{20}) \cdot A, \\
\frac{\mathrm{d}IL_{17/22}}{\mathrm{d}t} &= il_{172} \cdot T + a_{2il17} \cdot A - il_{1720} \cdot IL_{17/22}, \\
\frac{\mathrm{d}IL_{23}}{\mathrm{d}t} &= il_{232} \cdot DC - il_{2320} \cdot IL_{23}, \\
\frac{\mathrm{d}TNF_\alpha}{\mathrm{d}t} &= tnf_2 \cdot T + a_{2tnf} \cdot A - tnf_{20} \cdot TNF_\alpha, \\
\frac{\mathrm{d}GF}{\mathrm{d}t} &= sc_{2gf} \cdot SC + ta_{2gf} \cdot TA - gf_{20} \cdot GF, \\
\frac{\mathrm{d}G}{\mathrm{d}t} &= gd_{\mathrm{abs}} \cdot GD - g_{20} \cdot G, \\
\frac{\mathrm{d}GD}{\mathrm{d}t} &= dose_{\mathrm{amt}} \cdot u_{\mathrm{gus}}(t) - gd_{\mathrm{abs}} \cdot GD.
\end{aligned}
\tag{7}
$$

#### 2 Parameter search

Parameter estimation proceeded through successive extended searches, using promising parameter sets from earlier rounds as starting points for subsequent refinement. Initial searches used a quasi-steady-state approximation (QSSA) for $IL_{17/22}$, $IL_{23}$, $TNF\alpha$, and $GF$, reducing the number of dynamic variables. Their dynamics were subsequently restored, and the resulting thirteen-state ODE model was refitted using the QSSA estimates as initial guesses. The search workflow combined Latin-hypercube sampling, Nevergrad’s `TwoPointsDE` differential-evolution optimizer, and bounded Nelder–Mead local refinement. We used ChatGPT-6.1 Sol to assist with the final refinement of the model parameters.

Most parameters of the Shmarov model were fixed; the adjustable baseline parameters were $n$, $t_2$, $t_{20}$, $dc_{vm}$, and $dc_{kp}$. Three of these parameters were assumed rather than experimentally estimated in the original study, while the two T-cell parameters were refitted to accommodate the explicit separation of TRM and non-TRM T-cell compartments. Additional search coordinates controlled TRM recruitment, turnover and activation, cytokine production and cooperation, and guselkumab exposure. Parameter values are listed in Table 2.

The final objective combined weighted residuals for relapse time, the TRM calibration bounds, and several other biological constraints. Additional criteria constrained relapse after withdrawal and sustained suppression during continued treatment. Counterfactual checks required relapse to disappear when $Q$ and $A$ were reset to their healthy-equilibrium values at withdrawal. Candidate evaluation required exactly two stable and one unstable untreated equilibrium in the biologically admissible interior.

### 3 Equilibria

Table 1: Steady-state values and stability of the untreated system.

| **Variable** | **Healthy** | **Transition** | **Lesional** |
|---|---:|---:|---:|
| | (stable) | (unstable) | (stable) |
| SC | 5140.64 | 6332.51 | 19547.31 |
| TA | 28905.16 | 35577.14 | 109551.94 |
| D | 67525.56 | 84546.71 | 273928.19 |
| DC | 1422.01 | 1710.28 | 4957.15 |
| T | 1904.61 | 2290.20 | 6630.09 |
| Q | 616.72 | 767.20 | 3163.66 |
| A | 71.02 | 115.15 | 558.20 |
| $IL_{17/22}$ | 27.45 | 33.58 | 101.53 |
| $IL_{23}$ | 38.96 | 46.86 | 135.81 |
| TNF$\alpha$ | 27.45 | 33.58 | 101.53 |
| GF | 932.76 | 1148.21 | 3536.97 |
| G | 0.00 | 0.00 | 0.00 |
| GD | 0.00 | 0.00 | 0.00 |

### 4 Parameter values

Table 2: Parameter values of the TRM model.

| **Parameter group** | **Parameter** | **Value** |
| --- | --- | ---: |
| Shmarov model parameters | $p$ | 2 |
| | $dc_{\text{vm}}$ | 5767.8663133760665 |
| | $dc_{\text{half}}$ | 1701.1685266957023 |
| | $dc_{\text{kp}}$ | $1.4247435389990098 \times 10^{16}$ |
| | $n$ | 5 |
| | $t_2$ | 60.08648812546068 |
| | $t_{20}$ | 1.2227497741282052 |
| TRM replenishment and turnover | $q_{\text{recruit}}$ | 0.0060329320545424135 |
| | $EC_{rep}$ | 47.25010698681618 |
| | $h_{rep}$ | 1 |
| | $q_{20}$ | 0.006615602825896309 |
| | $a_{2q}$ | 0.06262283598231069 |
| | $a_{20}$ | 0.01566685990443156 |
| TRM activation | $w_0$ | $4.062148919786251 \times 10^{-8}$ |
| | $w_{act}$ | 0.013817682884432225 |
| | $EC_{act}$ | 35.075652882424976 |
| | $h_{act}$ | 6 |
| Cytokine production per activated TRM cell | $a_{2il17}$ | 0.7000000002024951 |
| | $a_{2tnf}$ | 0.7000000002024951 |
| Guselkumab exposure | $g_{\text{bind}}$ | 52.08806690035954 |
| | $gd_{\text{abs}}$ | 0.5404695915037278 |
| | $g_{20}$ | 0.04620981202691187 |
| | $dose_{\text{amt}}$ | 0.017168486338410095 |
| | $h_{eff}$ | 1 |

The dendritic-cell half-saturation level is $dc_{\text{half}} = dc_{\text{kp}}^{1/n}$.

Table 3: Model parameter descriptions

| **Name** | **Description** |
| --- | --- |
| *Keratinocytes* | |
| $sc_2$ | SC production rate constant |
| $sc_{20}$ | Proliferation limiting factor for SC |
| $sc_{2ta}$ | TA production rate constant by SC |
| $ta_2$ | TA production rate constant |
| $ta_{20}$ | Proliferation limiting factor for TA |
| $ta_{2d}$ | Differentiation rate constant |
| $d_{20}$ | Differentiation limiting factor |
| $d_{desq}$ | Desquamation rate constant |
| $b_{ap}$ | Basal apoptosis rate |
| $p$ | Coefficient for limiting keratinocytes growth |
| *Immune cells* | |
| $dc_{vm}$ | Maximum activation rate constant of DC |
| $dc_{kp}$ | Dissociation constant in Hill equation for DC |
| $dc_{act}$ | Basal activation rate constant of DC |
| $dc_{20}$ | Deactivation rate constant of DC |
| $n$ | Hill coefficient for DC |
| $t_2$ | T cells activation rate constant |
| $t_{20}$ | T cells deactivation rate constant |
| $a_{2q}$ | TRM return to quiescence rate |
| $q_{20}$ | Quiescent TRM loss rate |
| $a_{20}$ | Active TRM loss rate |
| $q_{recruit}$ | Q recruitment rate from T |
| $w_0$ | TRM activation background rate |
| $w_{act}$ | IL-23 related TRM activation rate |
| *Cytokines* | |
| $il_{172}$ | IL-17 production rate constant by T cells |
| $a_{2il17}$ | Constant IL-17/IL-22 production rate per activated TRM cell |
| $il_{1720}$ | IL-17 degradation rate constant |
| $il_{232}$ | IL-23 production rate constant by dendritic cells |
| $il_{2320}$ | IL-23 degradation rate constant |
| $tnf_2$ | TNF$\alpha$ production rate constant by T cells |
| $a_{2tnf}$ | Constant TNF$\alpha$ production rate per activated TRM cell |
| $tnf_{20}$ | TNF$\alpha$ degradation rate constant |
| $sc_{2gf}$ | GF production rate constant by SC |
| $ta_{2gf}$ | GF production rate constant by TA |
| $gf_{20}$ | GF degradation rate constant |

*Continued on next page*

**Table 3 (continued)**

| **Name** | **Description** |
| --- | --- |
| *Therapy* | |
| $gd_{abs}$ | absorption rate |
| $g_{20}$ | G clearance rate |
| $dose_{amt}$ | depot-input amplitude in exposure units per day |
| $g_{bind}$ | effective neutralization control |
| $h_{eff}$ | Hill coefficient of effective IL-23 compartment |
| *TRM Hill functions* | |
| $EC_{rep}, EC_{act}$ | Hill-functions corresponding half maximal effective concentration |
| $h_{rep}, h_{act}$ | corresponding Hill coefficients |

### 5 Alternative parameterization

To investigate whether delayed autonomous relapse depends on the slower decline in TRM abundance observed in the reference parameterization, we examined an alternative parameter set within the same model framework that more closely reproduces the relative decline in CD8+ TRM counts estimated from the GUIDE trial. The alternative parameterization of the same model reproduced delayed autonomous relapse despite a more pronounced decline in TRM abundance. Under continued guselkumab treatment, the modeled TRM population declined to 34.7% and 9.5% of its pretreatment lesional value at weeks 28 and 68, respectively, closely approximating the GUIDE-derived relative values [1]. All three counterfactual experiments yielded the same qualitative conclusions as for the reference parameterization. These results demonstrate that delayed autonomous relapse in the model does not require the psoriasis-prone TRM population to decline more slowly than the broader $CD8^+$ TRM population measured in GUIDE.

A quantitative comparison of the two parameterizations is presented in Table 4. The alternative parameter set is available on Zenodo.

Table 4: **Comparison of the reference and alternative parameterizations.** Relative TRM abundance is expressed as a percentage of the pretreatment lesional value.

| Quantity | Reference | Alternative |
| --- | ---: | ---: |
| TRM abundance at healthy equilibrium | 687.74 | 365.71 |
| TRM abundance at psoriatic equilibrium | 3721.86 | 4254.40 |
| Relative TRM abundance at week 4 | 90.5% | 86.2% |
| Relative TRM abundance at week 28 | 46.2% | 34.7% |
| Relative TRM abundance at week 68 | 17.1% | 9.5% |
| Week-28 TRM abundance relative to healthy | 2.50 | 4.04 |
| Quiet period (weeks) | 13.34 | 15.24 |
| Duration of 10–90% relapse (weeks) | 6.80 | 5.99 |
| Quiet period after drug removal (weeks) | 5.92 | 5.76 |
| Perturbations satisfying all robustness criteria | 14/76 | 15/76 |
